# Exploration of the Natural Antibiotic Alahopcin and Its Synthetic Analogs

**DOI:** 10.64898/2026.11.25.769009

**Authors:** Zachary T. Lane, Xiaoling Chen, Lee Wright, Dennis L. Wright

## Abstract

Antimicrobial resistance and multi-drug resistance have generated a prevalent problem to novel antibiotic discovery leading to wide-spread deaths exceeding other infectious diseases. In particular, Gram-negative antibiotics become more difficult to generate due to their cellular structures. The need to explore novel targets can allow for generation of more efficacious antibiotics and natural products offer a promising avenue. Hydroxamate natural products have previously been explored and demonstrated to be promising compounds for antibiotic design. Many of these compounds have been long forgotten during the Golden Era of antibiotic drug discovery and re-exploring these compounds can be advantageous. Alahopcin and Dealanylalahopcin, cyclic hydroxamate pyrrolidone’s are two such compounds that are produced by an Actinomycetes that mimics a similar structure of a previously discovered, SF-2312. This work demonstrates that small modifications to amino acid substitutions generate nanogram antibiotic activity against *E. coli* and low toxicity to mammalian cells. In addition, a new derivative was generated from the natural product pharmacophore with phenylalanine eliciting similar activities to the naturally occurring hydroxamate. This work provides a new potential targeting mechanism for antibiotic discovery and design utilizing natural products.

## Drug resistant bacteria are a continuously emerging threat

Whether they be Gram-positive or Gram-negative, the bacteria we share the planet with continue to evolve around the therapeutics we create to keep them at bay.^1–4^ This, of course, comes as no surprise given their rate of mutation and the heavy use of antibiotics worldwide. As a result, there is a constant need for new therapeutics and new approaches for combatting pathogenic bacteria. Next generation antibacterial agents^5^, combination therapies^6,7^ and antibiotic stewardship programs^8–11^ are some of the ways therapies evolve in response to these persistent, but changing, threats. One promising approach to keeping ahead of resistance is to identify new antimicrobial drug targets, which are especially important considering the limited number of pathways exploited by current antibacterial agents and the resistance phenomena that ultimately restricts their clinical utility.^12^

## Natural products as a source of antibacterial agents

For decades, pharmaceutical companies pursued the identification of new antibacterial secondary metabolites derived from plants, algae and especially microorganisms (i.e. *Streptomyces spp.* and other Actinomycetes).^13,14^ Tetracyclines, aminoglycosides, glycopeptides and macrolides are a direct result of these discovery efforts. However, as antimicrobial agents became widely available and less profitable these discovery efforts to other therapeutic areas and these efforts faded.^14^ Unfortunately, this change in focus occurred alongside the emergence of highly drug-resistant organisms, especially Gram-negative pathogens. While there are still efforts to identify new natural product anti-infectives^15^, there is a clear need to identify new targets that can fill the void produced when agents lose their utility owing to widespread resistance. We are interested in an alternative approach that begins with previously identified natural product leads that, for various reasons, were not more fully developed.^14,15^ While many natural products targeting Gram-positive bacteria are large, architecturally complex and hydrophobic, there are also known compounds with low-molecular weight, higher polarity and other features more predictive of Gram-negative permeation. These compounds could serve as new valuable leads to address Gram-negative pathogens or as molecular probes to identify new antibacterial targets.

## Hydroxamates and phosphonic-hydroxamate natural products

We have become specifically interested in small, hydrophilic natural products containing metal-directed functionality. Direct engagement of bound Fe(III), Zn(II) or Mg(II)) is often a high affinity interaction for inhibition of metalloenzymes.^16,17^ In addition, it may also help facilitate penetration of Gram-negative bacteria^18^ through self-promoted uptake.^19^

Hydroxamates interact with metal cations and can be found in antibiotics such as the natural product actinonin^20^ (peptide deformylase inhibitor) and the synthetic LpxC inhibitor ACHN-975^21^ (Achaogen), both of which target Gram-negative organisms (**Figure 1a**). Many natural hydroxamates also contain a phosphonate, such as in fosmidomycin^22^ and FR900098^23^ (**Figure 1b**). These compounds likely enter bacteria through porins^24^ and the inner membrane via phosphate transporters. The requirement for active transport is known for other phosphonate natural products such as fosfomycin^25^ (MurA inhibitor) and alaphosphin^26^ (alanine racemase inhibitor) which was taken into clinical trials in the 1980s.^27,28^ Fosfomycin^25^ also relies on transporters such as GlpT and the hexose phosphate transporter (UhpT)^25,29^, while the phosphonopeptide alaphosphin uses a peptide transports (DppA) to cross the inner membrane.^26^

**Figure 1.**
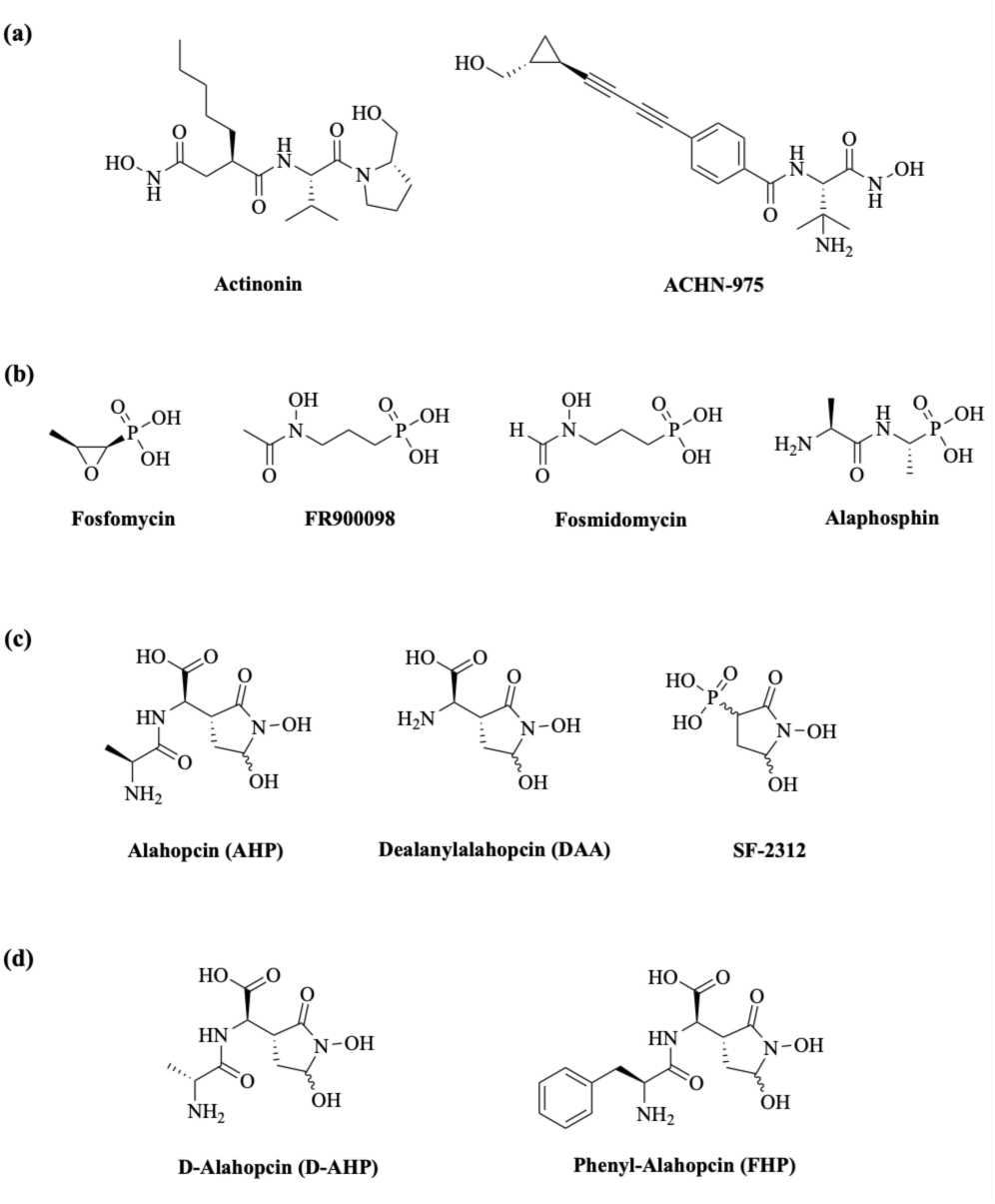
(a) hydroxamate antibacterials (b) phosphonate antibacterials (c) new compounds under investigation (d) newly synthesized analogs.

We have been interested in related compounds that contain a hydroxamate embedded in a cyclic array (**Figure 1c**). The unusual peptidic hydroxamate alahopcin (AHP)^30,31^ and the truncated metabolite dealanylalahopcin (DAA)^32^ were isolated in Japan in the early 1980s and reported to have activity against Gram-negative species. A similar, yet distinct antibiotic from *Micromonospora sp.,* known as SF-2312^33^, was reported by a Japanese pharmaceutical company in 1986 and later shown to inhibit the metabolic enzyme enolase.^34^ An important distinction between AHP/DAA and SF-2312 was the substitution of the pendant amino acid unit with a phosphonate. In this study, we prepared AHP, DAA, and two novel synthetic analogs — phenyl-alahopcin (FHP) and D-alanyl alahopcin (D-AHP) — using modifications of the published routes (**Figure 1d**). Herein, we demonstrate that AHP and FHP exhibit potent activity against *Escherichia coli* and extended-spectrum β-lactamase (ESBL)-producing strains of *E. coli* and *Klebsiella pneumoniae*. Importantly, both compounds displayed low cytotoxicity toward eukaryotic cells, highlighting the potential of AHP as a promising lead for the development of new antibiotics against resistant Gram-negative pathogens.

## RESULTS AND DISCUSSION

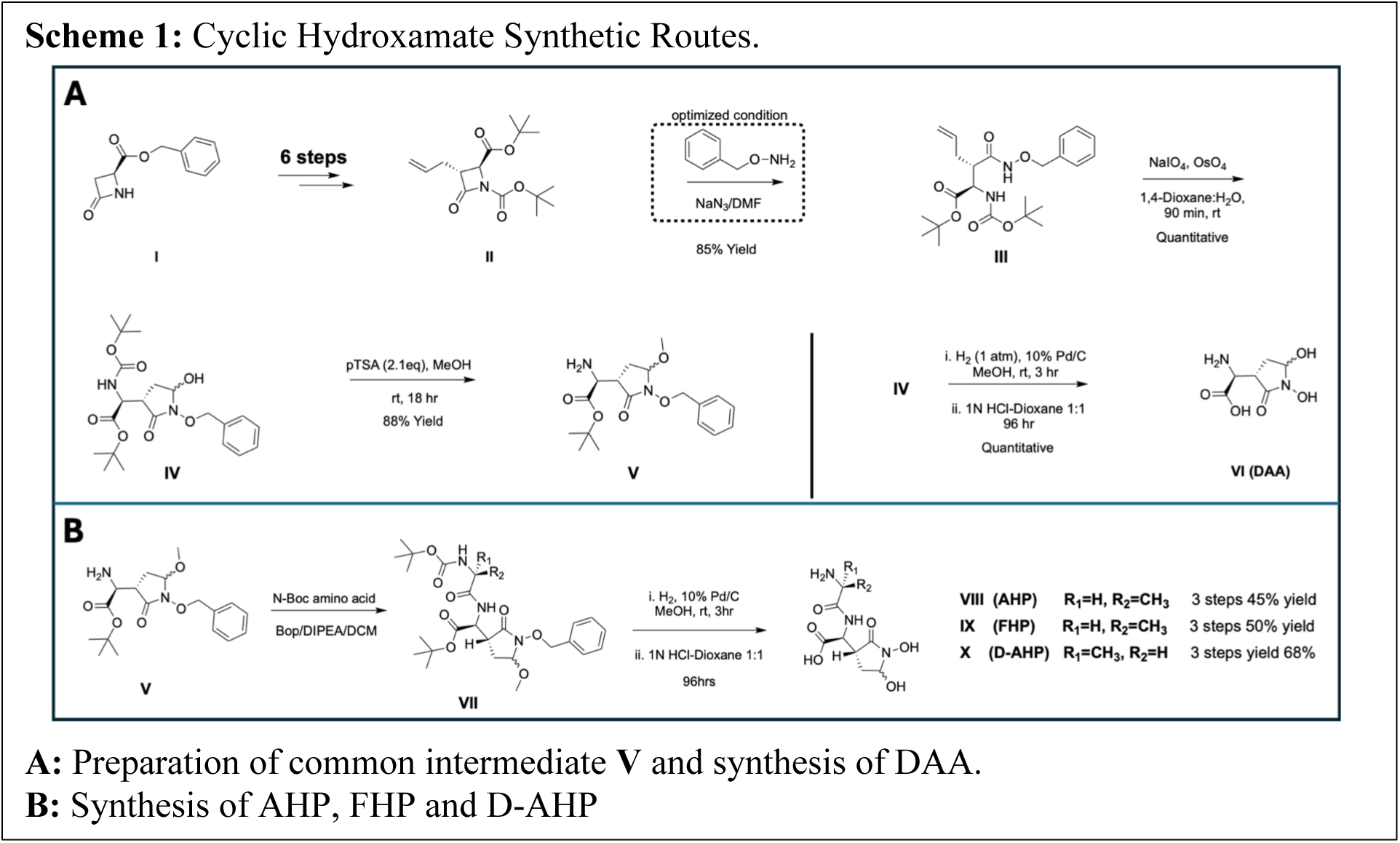

### Compound Synthesis

The four test compounds, alahopcin (AHP), D-alanyl alahopcin (D-AHP), dealanylalahopcin (DAA), and phenyl-alahopcin (FHP) were prepared using a modification of the syntheses reported by Baldwin *et al*. (Scheme 1A). The commercially available β-lactam benzyl (S)-(–)-4-oxo-2-azetidinecarboxylate (**I**) was converted to intermediate (**II**) over six steps with yields comparable to those reported by Baldwin.^35–37^ However, the subsequent ring-opening of the azetidinone with sodium ethanethiolate gave low yields and a complex, intractable mixture. This issue was resolved by replacing thiolate with sodium azide (NaN₃) in the presence of *O*-benzylhydroxylamine, which afforded intermediate (**III**) in 90% yield.^38^ Pyrrolidine ring formation was accomplished *via* oxidative cleavage using osmium tetroxide and sodium metaperiodate to give the hemiaminal (**IV**). Next, intermediate (**IV**) was converted to O-methyl aminal (**V**) using *p*-tolunesufonic acid in anhydrous methanol. At this stage, the synthetic route diverged to access the four different analogs. Global deprotection of intermediate (**IV**) using palladium-catalyzed hydrogenolysis and HCl directly afforded DAA (**VI**) as the final product. For the other three compounds, intermediate (**V**) was coupled to the *N*-Boc-protected amino acids (L-alanine, D-alanine, and L-phenylalanine) using benzotriazole-1-yloxytris (dimethylamino)phosphonium hexafluorophosphate (BOP) (Scheme 1B). Global deprotection was then achieved using Pd/C, H₂ followed by treatment with aqueous HCl in dioxane to furnish the target compounds **VIII** (AHP), **IX** (FHP), and **X** (D-AHP). The optimized version of the published synthetic routes provides a flexible means to generate large quantities of AHP and DAA, as well as diverse side-chain analogs such as FHP and D-AHP.

### Antimicrobial testing

We first sought to establish baseline antimicrobial spectrum for the four hydroxamates against a representative panel of ATCC test strains. Susceptibility was tested against control strains of the ESKAPE-E^39^ pathogens (*Enterococcus faecalis*, *Staphylococcus aureus*, *Klebsiella pneumoniae*, *Acinetobacter baumannii*, *Pseudomonas aeruginosa*, *Enterobacter cloacae* and *Escherichia coli*) in M9 minimal media. In preliminary growth controls, *E.* faecalis, *K.* pneumoniae, *A. baumannii*, and *E. cloacae* failed to reach the predefined growth threshold in the absence of supplemented M9 minimal media within 48hrs. To resolve this, previous literature has demonstrated cultivation with the addition of casamino acids which were hydrolyzed from casein.^40,41^ M9 minimal media was supplemented with 0.1%(w/v) casamino acids for *E. faecalis, A. baumannii,* and *E. cloacae*. For *S. aureus* and *K. pneumoniae*, were supplemented with 0.5%(w/v) casamino acids. FeCl_3_ was also evaluated as a supplementation, though did not improve growth.^42^ Results of this primary antibacterial screen are presented in **Table 1**. Both AHP and FHP demonstrated remarkably potent activity against *E. coli*, (MICs of 3 ng/mL and 6 ng/mL, respectively) with more modest activity observed against *E. cloacae*, and *S. aureus* (3.12-6.25 mg/mL). Significantly weaker activity was observed against the ATCC strains of *K. pneumoniae*, *E. faecalis* and *A. baumannii.* The only sizeable disconnect between the two compounds was seen with *P. aeruginosa,* where AHP shows good potency while FHP appears virtually inactive. In contrast to the dipeptide-like AHP/FHP, the truncated secondary metabolite DAA only showed appreciable activity against *E. coli* and *P. aeruginosa*, albeit at higher doses (MIC∼3µg/mL). Most notably, the unnatural D-isomer of AHP, D-AHP, showed no antimicrobial activity whatsoever against all pathogens tested. This important finding indicates that the activity of AHP has a strong stereochemical preference for the natural amino acid isomer, likely related to either uptake or target-level activity.

**Table 1.** Preliminary screening against a standard strain priority-pathogen panel.

|  | ***E. Coli***<br>**BW25113** | ***E. faecalis***<br>**ATCC 29212<sup>\*</sup>** | ***S. aureus***<br>**ATCC 43300<sup>\*\*\*</sup>** | ***K. pneumoniae***<br>**ATCC10031<sup>\*\*\*</sup>** | ***A. baumannii***<br>**ATCC 19606<sup>\*</sup>** | ***P. aeruginosa***<br>**ATCC 27853** | ***E. cloacae***<br>**ATCC 13047<sup>\*</sup>** |
|---|---|---|---|---|---|---|---|
| **AHP** | 0.0024 | 25 | 3.125 | 12.5 | 25 | 1.56 | 6.25 |
| **FHP** | 0.005 | 25 | 6.25 | 25 | >50 | 50 | 6.25 |
| **D-AHP** | >50 | >50 | >50 | >50 | >50 | 50 | >50 |
| **DAA** | 3.13 | >50 | >50 | >50 | 50 | 3.125 | >50 |
| **NIF** | 0.195 | 6.25 | 3.125 | 12.5 | 50 | >50 | 12.5 |
| **TMP** | 0.195 | <0.781 | 0.781 | 0.781 | 25 | >50 | <0.781 |

\* 0.1% Casamino acids added to media
\*\*\* 0.5% Casamino acids added to media

### AHP, FHP and DAA show consistent activity against drug resistant isolates of *E. coli* and *K. pneumoniae*

The most exciting results from the primary screen were the extreme potency against *E. coli* as well as significant activity against the highly difficult to treat pathogen *P. aerugenisa*.^43^ Accordingly, we sought to expand testing to a much wider panel of contemporary clinical isolates to determine how robust the activity was and to determine how major resistance mechanisms might impact the activity of the hydroxamates. We also chose to expand testing against strains of *K. pneumonia* even though we only observed weak activity against the ATCC strain. We felt that the high degree of drug susceptibly often observed between the two organisms^44^ suggested that other strains of *K. pneumoniae* may be more sensitive to the agents. The three active compounds (AHP, FHP and DAA) were first screened against isolates from two CDC antimicrobial resistant libraries (*E. coli* and *K. pneumoniae*). **Table 2** shows the results of screening against resistant *E. coli* strains, where both AHP and FHP displayed consistently strong activity (range: 0.002-0.006 µg/mL and 0.006-0.012 µg/mL, respectively) indicating that the common modes of *E. coli* resistance do not diminish AHP/FHP potency. Many of the strains tested contained resistances to TMP and other front-line antibiotics. AHP and FHP demonstrated they were able to elude this resistance mechanism. While many of the strains showed similar levels of sensitivity to DAA as the ATCC strain, it is worthy of note that three isolates from the *E. coli* panel demonstrated increased susceptibility (∼8-fold). Strains 1017, 1025 and 1038 that showed a sub-microgram per milliliter activity demonstrated to have similar CTX-M resistances.

**Table 2.** Evaluation of AHP, FHP, DAA, NIF, and TMP against *E. coli* strains.

|  | **AR# 1007** | **AR# 1012** | **AR# 1015** | **AR# 1017** | **AR# 1019** | **AR# 1023** | **AR# 1025** | **AR# 1027** | **AR# 1029** | **AR# 1031** | **AR# 1033** | **AR# 1034** | **AR# 1035** | **AR# 1037** | **AR# 1038** | **AR# 1039** |
|---|---|---|---|---|---|---|---|---|---|---|---|---|---|---|---|---|
| **AHP** | 0.002 | 0.006 | 0.012 | 0.006 | 0.006 | <0.006 | <0.006 | <0.006 | 0.006 | 0.006 | 0.006 | <0.006 | 0.006 | 0.006 | <0.006 | <0.006 |
| **FHP** | 0.01 | 0.012 | 0.024 | 0.012 | 0.012 | 0.012 | <0.006 | 0.012 | 0.012 | 0.012 | 0.012 | 0.012 | 0.012 | 0.012 | <0.006 | 0.006 |
| **DAA** | 1.56 | 1.56 | 1.56 | 0.195 | 1.56 | 1.56 | 0.195 | 1.563 | 1.563 | 1.563 | 1.563 | 1.563 | 1.563 | 1.563 | 0.195 | 0.781 |
| **NIF** | 0.781 | 1.56 | N/D | N/D | N/D | N/D | N/D | N/D | N/D | N/D | N/D | N/D | N/D | N/D | N/D | N/D |
| **TMP** | >8.0 | <0.5 | >8.0 | <0.5 | >8.0 | <0.5 | >8.0 | >8.0 | >8.0 | >8.0 | <0.5 | >8.0 | <0.5 | >8.0 | <0.5 | >8.0 |

In contrast to the original ATCC strain of *K. pneumoniae*, AHP and FHP both showed very strong and consistent activity against the drug-resistant isolates tested (**Table 3**; range: 0.049-0.391 µg/mL and 0.098-0.781 µg/mL, respectively). DAA, on the other hand, was inactive across the panel. Interestingly, while the ATCC strain required casamino acid supplementation to grow, the CDC strains did not. These results suggest that AHP/FHP, but not DAA, activity could be antagonized by the supplement meaning that their uptake could be mediated by dipeptide transporters, but further experimentation is needed to confirm these claims. Furthermore, this reinforces the notion that DAA enters bacteria via a different mechanism/transport system. In addition, the good levels of potency for AHP/FHP across the panel show that the AHP mode of action is unperturbed by common mechanisms of resistance in *K. pneumoniae*.

**Table 3.** Evaluation of AHP, FHP and DAA against a panel of *K. pneumoniae* strains.

|  | **AR# 1008** | **AR# 1009** | **AR# 1016** | **AR# 1018** | **AR# 1020** | **AR# 1022** | **AR# 1024** | **AR# 1026** | **AR# 1028** | **AR# 1030** | **AR# 1032** |
|---|---|---|---|---|---|---|---|---|---|---|---|
| **AHP** | <0.781 | 0.156 | 0.391 | 0.391 | 0.195 | 0.195 | 0.098 | 0.098 | 0.049 | 0.195 | 0.391 |
| **FHP** | <0.781 | 0.313 | 0.781 | 0.781 | 0.391 | 0.391 | 0.195 | 0.391 | 0.098 | 0.391 | 0.781 |
| **DAA** | >50 | >50 | >50 | >50 | >50 | >50 | N/D | N/D | N/D | N/D | N/D |
| **NIF** | 12.5 | 25 | N/D | N/D | N/D | N/D | 25 | 25 | >50 | 6.25 | 25 |
| **TMP** | >8.0 | >8.0 | >8.0 | >8.0 | >8.0 | >8.0 | >8.0 | >8.0 | >8.0 | >8.0 | >8.0 |

Note: AR#1008 is *K. oxytoca*

### Susceptibility of *P. aeruginosa* to AHP and DAA is uncoupled

Finally, we surveyed the activities of AHP and DAA against 21 different strains from the CDC panel of drug-resistant *P. aeruginosa* (**Table 4**). Unlike results from the ESBL panel, several strains of *P. aeruginosa* demonstrated increased resistance to AHP (e.g. MIC ≥25 µg/mL for AR #233, #254, #260, #265, #266, #270, and #763). This difference in profile is likely attributed to the fundamental differences in the two bacteria. *Pseudomonas aeruginosa* possesses a markedly less permeable outer membrane than *E. coli*, relying on substrate-specific channels rather than the abundant general porins (OmpF/OmpC) that facilitate entry of small hydrophilic molecules. In addition, its dipeptide ABC transporter employs multiple periplasmic binding proteins (DppA1–A5) with distinct and often narrow ligand specificities, in contrast to the single DppA of *E. coli*.

**Table 4.** Evaluation of AHP and DAA against a panel of *P. aeruginosa* strains.

|  | **AR# 0229** | **AR# 0230** | **AR# 0231** | **AR# 0232** | **AR# 0233** | **AR# 0235** | **AR# 0236** | **AR# 0238** | **AR# 0239** | **AR# 0246** | **AR# 0250** |
|---|---|---|---|---|---|---|---|---|---|---|---|
| **AHP** | 6.25 | 12.5 | 3.125 | 3.125 | 25 | 3.125 | 3.125 | 0.781 | 3.125 | 3.125 | 3.125 |
| **DAA** | 3.125 | 6.25 | 3.125 | 3.125 | 6.25 | 1.563 | 3.125 | 3.125 | 3.125 | 3.125 | 3.125 |
| **NIF** | >50 | >50 | >50 | >50 | >50 | >50 | >50 | >50 | >50 | >50 | >50 |
|  | **AR# 0251** | **AR# 0254** | **AR# 0256** | **AR# 0258** | **AR# 0260** | **AR# 0265** | **AR# 0266** | **AR# 0270** | **AR# 0763** | **AR# 0770** |  |
| **AHP** | 6.25 | 25 | 6.25 | 6.25 | 50 | 25 | 25 | 25 | 25 | 6.25 |  |
| **DAA** | 6.25 | 6.25 | 3.125 | 3.125 | 6.25 | 6.25 | 6.25 | 6.25 | 12.5 | 6.25 |  |
| **NIF** | >50 | >50 | >50 | >50 | >50 | >50 | >50 | >50 | >50 | >50 |  |

**Table 5:**
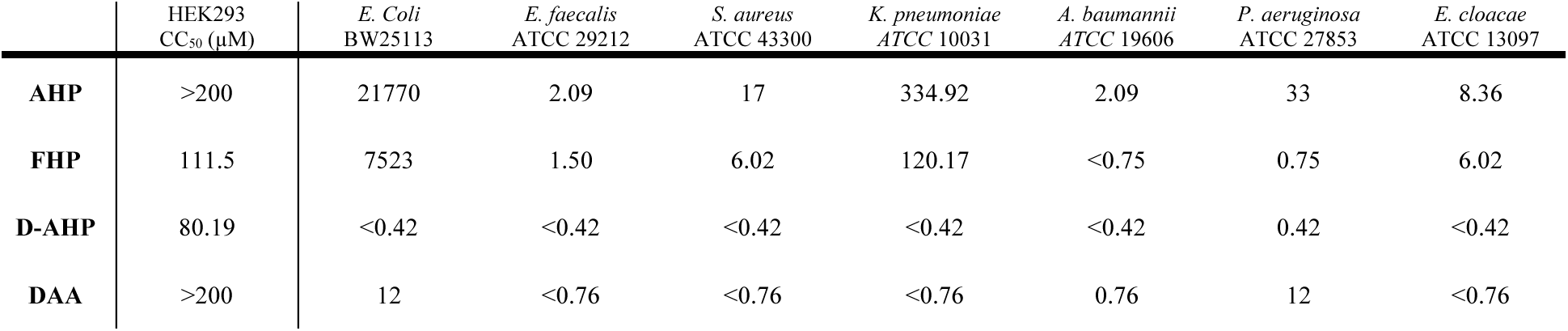
Cytotoxicity and Selectivity Indexes.

|  | HEK293<br>CC<sub>50</sub> (µM) | *E. Coli*<br>BW25113 | *E. faecalis*<br>ATCC 29212 | *S. aureus*<br>ATCC 43300 | *K. pneumoniae*<br>*ATCC* 10031 | *A. baumannii*<br>*ATCC* 19606 | *P. aeruginosa*<br>ATCC 27853 | *E. cloacae*<br>ATCC 13097 |
|---|---|---|---|---|---|---|---|---|
| **AHP** | >200 | 21770 | 2.09 | 17 | 334.92 | 2.09 | 33 | 8.36 |
| **FHP** | 111.5 | 7523 | 1.50 | 6.02 | 120.17 | <0.75 | 0.75 | 6.02 |
| **D-AHP** | 80.19 | <0.42 | <0.42 | <0.42 | <0.42 | <0.42 | 0.42 | <0.42 |
| **DAA** | >200 | 12 | <0.76 | <0.76 | <0.76 | 0.76 | 12 | <0.76 |

It is worthy of note that the activity of DAA was not similarly affected in theses strains (MIC = 1.563-6.25 µg/mL). This disparity may relate to the fact that *P. aeruginosa* expresses multiple high-capacity RND efflux systems (MexAB-OprM, MexXY-OprM, MexCD-OprJ and others) that are broader in substrate range and generally more potent than the principal *E. coli* pump AcrAB-TolC. Preferential recognition of AHP by one or more of these systems would selectively limit intracellular accumulation versus DAA.

### Minimum bactericidal concentrations (MBC) for AHP and FHP against *E. coli*

The potent activities of AHP and FHP prompted us to compare the bacteriostatic versus bactericidal nature of the two derivatives. MBCs were determined following standard methodology and compared to the MIC values for the same strain (**Table 4**). While both AHP and FHP exhibited MICs in the low ng/mL range, the measured minimum bactericidal concentrations were significantly higher (∼520 fold). This large difference could be related to target saturation, induction of stress responses that allow survival or compound efflux via RND, though further testing is required.

### Time-Kill kinetics of AHP and FHP in *E. coli*

We also compared the time-kill kinetics of AHP and FHP to trimethoprim (TMP) under identical conditions in M9 minimal media. (**Figure 2**) In all cases, the untreated control (black line) exhibited robust exponential growth. At 1× MIC (blue line), all compounds caused a clear reduction in growth rate, resulting in slower but continued increase in CFU over time. At 10× MIC (red line), complete bacteriostatic growth arrest is achieved, maintaining a flat CFU profile with no net increase or decrease in viable cells throughout the assay. These results demonstrate potent, dose-dependent bacteriostatic activity without bactericidal effects under the tested conditions. Furthermore, the bacteriostatic profiles of AHP/FHP may suggest a metabolic target for these compounds.^45^

**Figure 2:**
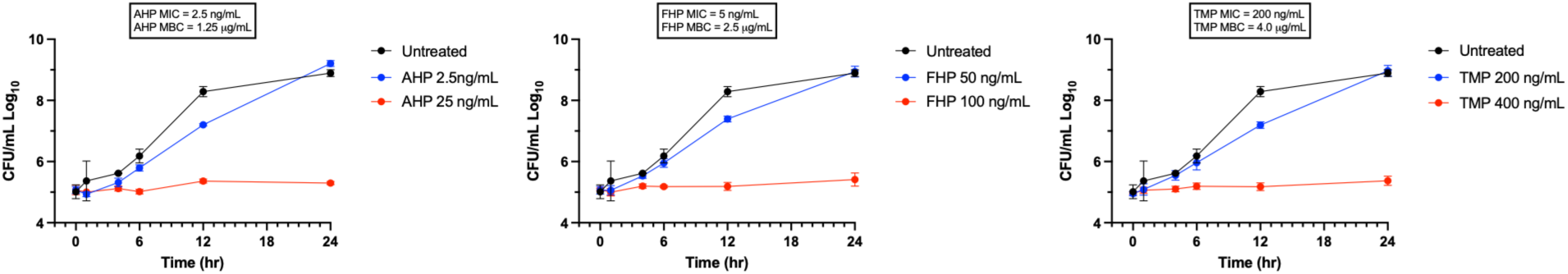
Kill curve kinetics assay exposed to known antibiotic and antimicrobial active cyclic hydroxamates. Drug concentrations were tested at 1X and 10X reported MICs. AHP - Alahopcin. FHP - Phenylalanyl-Alahopcin. TMP - Trimethoprim.

### AHP, FHP and DAA are non-toxic to eukaryotic cells

The potential for these compounds to exert their antimicrobial effects through a metabolic target raised the question of whether they would have deleterious effects on eukaryotic cells. Cell viability was assessed post treatment with AHP, FHP, DAA and D-AHP in HEK293 cells (ATCC CRL-1573) using CellTiter-Glo (Promega) assay to determine the 50% cellular cytotoxicity level (CC_50_). HEK293 cells were chosen to model a first pass organ that would be exposed to antibiotic agents. Both AHP and DAA gave CC_50_ values >200 mM, while FHP and D-AHP yielded CC_50_s of 80 mM and 111 mM, respectively. These values demonstrate that AHP is substantially more toxic to bacteria than mammalian cells, providing an excellent therapeutic window.

## EXPERIMENTAL SECTION

### General Chemical Synthesis Procedures

^1^H and ^13^C NMR spectra were run on Bruker AVANCE 500 MHz (Bruker) or Varian INOVA 600 (Agilent Technologies) spectrometers at 25°C. Data was processed using MestReNova 16.0 software. High Resolution Mass Spectrometry (HRMS) was performed on Synapt G2 (Waters) or Xevo TQ (waters). Flash column chromatography was performed on hand-packed silica gel (Sorbitech). Moisture-sensitive reactions were performed under inert gases (argon or nitrogen) and utilizing dry solvents.

### Lithium diisopropylamide preparation

To a vial with THF, diisopropylamine (1.2eq) was added and stirred at -78C for 10mins. n-BuLi (1.1eq) was then added dropwise at -78°C, stirred for 20min at same temperature, the raised temperature to 0°C, and stirred for 30mins to generate LDA *in situ*.^46^

### Compound 1 (Starting Material): (4S)-Benzyl azetidine-2-one-4-carboxylate

^1^H NMR (600 MHz, cdcl_3_) δ 7.36 (qd, *J* = 8.3, 4.0 Hz, 4H), 6.20 (s, 0H), 5.20 (d, *J* = 3.2 Hz, 2H), 4.21 (dt, *J* = 6.2, 3.0 Hz, 1H), 3.36 – 3.29 (m, 1H), 3.07 (ddd, *J* = 15.2, 5.1, 2.5 Hz, 1H). ^13^C NMR (151 MHz, cdcl_3_) δ 170.78, 166.21, 134.88, 128.73, 128.47, 67.47, 47.29, 43.57.

### Compound 2: (3R,4S)-t-butyl (N-t-butoxycarbonyl)azetidin-2-one-3-allyl-4-carboxylate

This protocol was adopted from Fan et al. (2023) (4S)-Benzyl azetidin-2-one-4-carboxylate (5.00g, 24.37mmol), t-butylchlorodimethylsilane (4.59g, 30.46mmol) and N,N’-diisopropylethylamine (6.368ml, 36.56mmol) were mixed in anhydrous DCM (55mL) and stirred at room temperature for 18 hours. Organic phase was then washed with 20% Ammonium Chloride, 3% citric acid aqueous solution, and brine. Following, organic phase was dried down (MgSO_4_) and gave crude product. Column Purification was then performed through elution with 10% EtOAc/Hexane (600mL) resulting in quantitative yield. ^1^H NMR (600 MHz, cdcl_3_) δ 7.38 – 7.33 (m, 3H), 5.18 (d, *J* = 4.2 Hz, 2H), 4.07 (tt, *J* = 5.8, 2.1 Hz, 1H), 3.32 (dddd, *J* = 15.3, 6.4, 4.2, 2.1 Hz, 1H), 3.10 – 3.03 (m, 1H), 0.95 – 0.90 (m, 8H), 0.26 – 0.22 (m, 2H), 0.12 – 0.04 (m, 3H). ^13^C NMR (151 MHz, cdcl_3_) δ 174.65, 173.47, 137.61, 131.34, 131.29, 69.94, 51.45, 46.58, 28.76, 21.12, -3.34, -3.72.

### Compound 3: (2S,3R)-t-butyl 2-(t-butoxycarbonylamino)-3-[(O-benzyl)hydroxyaminocarbonyl]hex-5-enoate

This protocol was adopted from Masson *et al*. (2021). (3R,4S)-t-butyl (N-t-butoxycarbonyl)azetidin-2-one-3-allyl-4-carboxylate **14** (500mg) was mixed with O-benzylhydroxylamine (2.5eq) in DMF (5mL). Sodium azide (10mg) was added, and mixture was stirred at rt for 16hrs. Following, 15mg of sodium azide was added and stirred at 40°C for 24hrs. Solution was then diluted in water, and desired crude product was extracted with EtOAc. Organic layer was then washed with brine, dried (Na_2_SO_4_/MgSO_4_), filtered, and concentrated. Purification was performed with 5-10% EtOAc/Hexane to elute O-benzylhydroxylamine followed by 10-12% EtOAc/Hexane with 0.1-0.2% MeOH to collect desired product. 650mg (Yield 85%). ^1^H NMR (600 MHz, cdcl_3_) δ 8.17 (s, 1H), 7.38 (s, 5H), 5.81 (s, 1H), 5.69 (s, 1H), 5.12 (d, *J* = 15.3 Hz, 1H), 5.06 (d, *J* = 12.2 Hz, 2H), 4.86 (d, *J* = 5.1 Hz, 2H), 4.32 (s, 1H), 4.11 (p, *J* = 6.2 Hz, 2H), 2.66 (s, 1H), 2.41 (d, *J* = 11.9 Hz, 1H), 2.36 – 2.30 (m, 1H), 2.04 (d, *J* = 4.4 Hz, 3H), 1.44 (t, *J* = 5.0 Hz, 21H), 1.25 (q, *J* = 6.3 Hz, 3H). ^13^C NMR (151 MHz, cdcl_3_) δ 131.86, 131.28, 63.04, 30.98, 30.55, 16.84.

### Compound 4: (3R)-3-[(1’S)-t-Butyl 1’-(t-butyloxycarbonylamino)acetate]-1-benzyloxy-5-hydroxy-2-oxopyrrolidine

To a solution of (2S,3R)-t-butyl 2-(t-butoxycarbonylamino)-3-[(O-benzyl)hydroxyaminocarbonyl]hex-5-enoate **15** (650mg) in H_2_O/1,4-Dioxane [1:1] (50mL), OsO_4_ (0.2eq) was added and stirred at rt for 30mins. Following, NaIO_4_ (3.0eq) was added in 3 increments over 1hr until solution became pale brown. Solution was then diluted with EtOAc and washed with Na_2_SO_4_, filtered and concentrated to afford product to be directly used in subsequent reaction. (Yield 89%) ^1^H NMR (600 MHz, cdcl_3_) δ 7.44 (d, *J* = 6.3 Hz, 2H), 7.41 (d, *J* = 5.8 Hz, 3H), 7.39 – 7.35 (m, 8H), 5.21 (d, *J* = 8.7 Hz, 1H), 5.11 – 5.04 (m, 2H), 5.01 (s, 3H), 4.79 (s, 1H), 4.33 (dd, *J* = 8.7, 3.6 Hz, 1H), 3.69 (s, 13H), 3.38 (s, 1H), 2.75 (s, 1H), 2.02 (dd, *J* = 10.0, 4.2 Hz, 3H), 1.86 (d, *J* = 13.9 Hz, 1H), 1.60 (s, 3H), 1.45 (d, *J* = 10.2 Hz, 30H). ^13^C NMR (151 MHz, cdcl_3_) δ 132.31, 131.34, 69.74, 30.95, 30.63.

### Compound 5: (3R)-3-[(1’S)-t-Butyl 1’-(amino)acetate]-1-benzyloxy-5-methoxy-2-oxopyrrolidine

(3R)-3-[(1’S)-t-Butyl 1’-(t-butyloxycarbonylamino)acetate]-1-benzyloxy-5-hydroxy-2-oxopyrrolidine **16** (645mg) was dissolved in MeOH (15mL) and pTSA (2.0eq) was stirred at rt for 15hrs. Crude product was concentrated, dissolved in DCM (70mL), washed with aqueous NaHCO_3_, brine, and organic layer was then dried down over Na_2_SO_4_. (Yield 68%). ^1^H NMR (600 MHz, cdcl_3_) δ 7.44 (s, 5H), 7.41 (s, 3H), 7.39 – 7.35 (m, 15H), 7.26 (d, *J* = 5.8 Hz, 7H), 5.31 – 5.28 (m, 3H), 5.19 – 5.10 (m, 2H), 5.04 – 4.98 (m, 7H), 3.51 – 3.47 (m, 3H), 3.44 – 3.37 (m, 12H), 1.52 – 1.42 (m, 67H). ^13^C NMR (151 MHz, cdcl_3_) δ 30.97, 30.62.

### Compound 6: Dealanylalahopcin (DAA)

To a solution of (3R)-3-[(1’S)-t-Butyl 1’-(t-butyloxycarbonylamino)acetate]-1-benzyloxy-5-hydroxy-2-oxopyrrolidine (0.08mmol), 10% Pd/C (15mg) was stirred in MeOH (5mL) under hydrogen gas for 3hrs. Resulting mixture was then filtered through a bed of Celite and concentrated. Crude product was used directly in subsequent reaction. Tert-Butyl (2S)-2-{[(2R)-2-[(tert-butoxycarbonyl)amino]propanoyl]amino}-2-[(3R)-1-hydroxy-5-methoxy-2-oxopyrrolidin-3-yl]acetate (0.114mmol) was added to a 1:1 mixture of 1N HCl:THF (2.4mL) and stirred for 96hrs. Mixture was then diluted in 10mL of H_2_O, washed with EtOAc (2x10mL), and aqueous layer was collected and lyophilized. (Yield 18.0mg) ^1^H NMR (600 MHz, d_2_o) δ 5.38 (s, 1H), 5.27 (dd, *J* = 8.9, 3.0 Hz, 2H), 5.22 – 5.13 (m, 5H), 4.87 (d, *J* = 8.4 Hz, 1H), 4.79 (d, *J* = 8.1 Hz, 2H), 4.18 – 4.05 (m, 16H), 3.51 (s, 1H), 3.44 (d, *J* = 17.4 Hz, 2H), 3.19 – 3.09 (m, 7H), 3.02 – 2.87 (m, 8H), 2.69 (s, 1H), 2.58 (s, 18H), 2.49 (t, *J* = 6.4 Hz, 2H), 2.34 (s, 1H), 2.30 – 2.22 (m, 5H), 2.16 – 2.01 (m, 10H), 1.59 (s, 1H), 1.53 (ddd, *J* = 13.5, 7.8, 5.1 Hz, 3H), 1.40 (d, *J* = 7.2 Hz, 1H), 1.35 (d, *J* = 12.5 Hz, 1H), 0.91 (dd, *J* = 18.9, 7.0 Hz, 1H), 0.82 (t, *J* = 6.9 Hz, 3H). [M+H] 191.

### Compound 7a (Yield 68%): (3R)-3-{(1’S)-t-butyl 1’-N-[(t-butoxycarbonyl)-(L)-alanylamino]acetate}-1-benzyloxy-5-methoxy-2-oxopyrrolidine

To a solution of N-Boc-(L)-alanine (1.1eq) in DCM (2.5mL), DIPEA (2.5eq) and BOP (1.1eq) were added and stirred at rt for 20mins. (3R)-3-[(1’S)-t-Butyl 1’-(amino)acetate]-1-benzyloxy-5-methoxy-2-oxopyrrolidine **17** (85mg) was then added and stirred at rt for an additional 1hr. Solution was then diluted in DCM (50mL), washed with saturated NaHCO_3_, brine, dried (Na_2_SO_4_), filtered, and concentrated. ^1^H NMR (500 MHz, CDCl_3_) δ 7.50 – 7.36 (m, 5H), 6.54 (d, *J* = 8.0 Hz, 1H), 5.11 (s, 1H), 5.08 (s, 2H), 4.68 (dd, *J* = 8.4, 3.4 Hz, 1H), 4.59 (d, *J* = 5.9 Hz, 1H), 4.18 (q, *J* = 7.1 Hz, 1H), 3.45 (s, 4H), 2.13 – 2.05 (m, 1H), 1.76 (s, 1H), 1.54 (s, 9H), 1.51 – 1.40 (m, 14H).

### Compound 7b (Yield 68%): (3R)-3-{(1’S)-t-butyl 1’-N-[(t-butoxycarbonyl)-(D)-alanylamino]acetate}-1-benzyloxy-5-methoxy-2-oxopyrrolidine

To a solution of N-Boc-(D)-alanine (1.1eq) in DCM (2.5mL), DIPEA (2.5eq) and BOP (1.1eq) were added and stirred at rt for 20mins. (3R)-3-[(1’S)-t-Butyl 1’-(amino)acetate]-1-benzyloxy-5-methoxy-2-oxopyrrolidine **17** (85mg) was then added and stirred at rt for an additional 1hr. Solution was then diluted in DCM (50mL), washed with saturated NaHCO_3_, brine, dried (Na_2_SO_4_), filtered, and concentrated. ^1^H NMR (600 MHz, cdcl_3_) δ 7.42 (ddd, *J* = 15.0, 6.7, 2.6 Hz, 1H), 7.36 (p, *J* = 3.8 Hz, 2H), 5.22 (d, *J* = 8.5 Hz, 0H), 5.05 – 4.94 (m, 1H), 4.34 – 4.26 (m, 1H), 3.38 (s, 2H), 3.34 (dt, *J* = 9.1, 4.9 Hz, 1H), 2.04 – 1.97 (m, 1H), 1.92 (ddd, *J* = 13.7, 9.2, 5.9 Hz, 1H), 1.49 (s, 7H), 1.44 (d, *J* = 17.5 Hz, 8H), 1.29 – 1.21 (m, 2H), 0.89 – 0.80 (m, 1H), 0.05 (s, 1H). ^13^C NMR (126 MHz, CDCl_3_) δ 169.28 (d, *J* = 5.1 Hz), 168.32, 156.60, 135.08, 129.80, 129.60, 129.07, 128.94, 128.56 (d, *J* = 7.5 Hz), 88.56 (d, *J* = 12.2 Hz), 82.81, 80.03 (d, *J* = 25.9 Hz), 78.12, 77.81, 77.27, 56.69, 56.43, 54.15, 53.46, 40.68, 40.44, 31.60, 28.32 (d, *J* = 3.7 Hz), 27.99, 27.56, 26.44, 22.66, 14.17 (d, *J* = 10.9 Hz), 1.03.

### Compound 7c (Yield 68%): (3R)-3-{(1’S)-t-butyl 1’-N-[(t-butoxycarbonyl)-(L)-phenylalanylamino]acetate}-1-benzyloxy-5-methoxy-2-oxopyrrolidine

To a solution of N-Boc-(L)-phenylalanine (1.1eq) in DCM (2.5mL), DIPEA (2.5eq) and BOP (1.1eq) were added and stirred at rt for 20mins. (3R)-3-[(1’S)-t-Butyl 1’-(amino)acetate]-1-benzyloxy-5-methoxy-2-oxopyrrolidine **17** (85mg) was then added and stirred at rt for an additional 1hr. Solution was then diluted in DCM (50mL), washed with saturated NaHCO_3_, brine, dried (Na_2_SO_4_), filtered, and concentrated. ^1^H NMR (600 MHz, cdcl_3_) δ 7.42 (ddd, *J* = 15.0, 6.7, 2.6 Hz, 1H), 7.36 (p, *J* = 3.8 Hz, 2H), 5.22 (d, *J* = 8.5 Hz, 0H), 5.05 – 4.94 (m, 1H), 4.34 – 4.26 (m, 1H), 3.38 (s, 2H), 3.34 (dt, *J* = 9.1, 4.9 Hz, 1H), 2.04 – 1.97 (m, 1H), 1.92 (ddd, *J* = 13.7, 9.2, 5.9 Hz, 1H), 1.49 (s, 7H), 1.44 (d, *J* = 17.5 Hz, 8H), 1.29 – 1.21 (m, 2H), 0.89 – 0.80 (m, 1H), 0.05 (s, 1H). ^13^C NMR (126 MHz, CDCl_3_) δ 169.28 (d, *J* = 5.1 Hz), 168.32, 156.60, 135.08, 129.80, 129.60, 129.07, 128.94, 128.56 (d, *J* = 7.5 Hz), 88.56 (d, *J* = 12.2 Hz), 82.81, 80.03 (d, *J* = 25.9 Hz), 78.12, 77.81, 77.27, 56.69, 56.43, 54.15, 53.46, 40.68, 40.44, 31.60, 28.32 (d, *J* = 3.7 Hz), 27.99, 27.56, 26.44, 22.66, 14.17 (d, *J* = 10.9 Hz), 1.03.

### Compound 8: Alahopcin (AHP)

To a solution of (3R)-3-{(1’S)-t-butyl 1’-N-[(t-butoxycarbonyl)-(L)-alanylamino]acetate}-1-benzyloxy-5-methoxy-2-oxopyrrolidine (0.172mmol), 10% Pd/C (25mg) was stirred in MeOH (5mL) under hydrogen gas for 3hrs. Resulting mixture was then filtered through a bed of Celite and concentrated. Crude product was used directly in subsequent reaction. Tert-Butyl (2S)-2-{[(2R)-2-[(tert-butoxycarbonyl)amino]propanoyl]amino}-2-[(3R)-1-hydroxy-5-methoxy-2-oxopyrrolidin-3-yl]acetate (0.114mmol) was added to a 1:1 mixture of 1N HCl:THF (4.6mL) and stirred for 96hrs. Mixture was then diluted in 10mL of H_2_O, washed with EtOAc (2x10mL), and aqueous layer was collected and lyophilized. (Yield 51.0mg) ^1^H NMR (600 MHz, d_2_o) δ 5.13 (dd, *J* = 12.4, 6.9 Hz, 1H), 4.35 (q, *J* = 7.1 Hz, 1H), 3.99 (dq, *J* = 14.2, 7.3 Hz, 2H), 3.17 (s, 1H), 3.06 (s, 1H), 2.95 (s, 2H), 2.83 (s, 1H), 2.53 (d, *J* = 16.4 Hz, 1H), 2.05 (dt, *J* = 14.1, 7.0 Hz, 1H), 2.01 – 1.94 (m, 1H), 1.45 – 1.40 (m, 6H), 1.38 – 1.30 (m, 4H). [M+H] 262.

### Compound 9: Phenylalanyl-Alahopcin (FHP)

To a solution of (3R)-3-{(1’S)-t-butyl 1’-N-[(t-butoxycarbonyl)-(L)-phenylalanylamino]acetate}-1-benzyloxy-5-methoxy-2-oxopyrrolidine (0.113mmol), 10% Pd/C (25mg) was stirred in MeOH (5mL) under hydrogen gas for 3hrs. Resulting mixture was then filtered through a bed of Celite and concentrated. Crude product was used directly in subsequent reaction. Tert-Butyl (2S)-2-{[(2R)-2-[(tert-butoxycarbonyl)amino]propanoyl]amino}-2-[(3R)-1-hydroxy-5-methoxy-2-oxopyrrolidin-3-yl]acetate (0.114mmol) was added to a 1:1 mixture of 1N HCl:THF (2.4mL) and stirred for 96hrs. Mixture was then diluted in 10mL of H_2_O, washed with EtOAc (2x10mL), and aqueous layer was collected and lyophilized. (Yield 22.4mg) ^1^H NMR (600 MHz, d_2_o) δ 7.31 – 7.21 (m, 9H), 7.20 – 7.12 (m, 6H), 5.15 – 5.09 (m, 2H), 4.19 (tt, *J* = 12.5, 6.5 Hz, 3H), 3.22 – 3.10 (m, 4H), 3.04 (ddd, *J* = 26.0, 13.9, 6.7 Hz, 5H), 2.76 (s, 1H), 2.60 (s, 1H), 2.54 – 2.40 (m, 1H), 2.03 (dt, *J* = 14.2, 7.1 Hz, 1H), 1.94 (ddd, *J* = 14.2, 9.2, 2.1 Hz, 1H), 1.47 – 1.40 (m, 1H), 1.31 (t, *J* = 13.7 Hz, 3H). ^13^C NMR (126 MHz, D_2_O) δ 133.57, 129.47, 129.18, 128.05, 81.36, 80.95, 54.33, 39.97, 36.63. [M+H] 338.

### Compound 10: D- Alanyl Alahopcin (D-AHP)

To a solution of (3R)-3-{(1’S)-t-butyl 1’-N-[(t-butoxycarbonyl)-(D)-alanylamino]acetate}-1-benzyloxy-5-methoxy-2-oxopyrrolidine (0.113mmol), 10% Pd/C (25mg) was stirred in MeOH (5mL) under hydrogen gas for 3hrs. Resulting mixture was then filtered through a bed of Celite and concentrated. Crude product was used directly in subsequent reaction. Tert-Butyl (2S)-2-{[(2R)-2-[(tert-butoxycarbonyl)amino]propanoyl]amino}-2-[(3R)-1-hydroxy-5-methoxy-2-oxopyrrolidin-3-yl]acetate (0.114mmol) was added to a 1:1 mixture of 1N HCl:THF (2.4mL) and stirred for 96hrs. Mixture was then diluted in 10mL of H_2_O, washed with EtOAc (2x10mL), and aqueous layer was collected and lyophilized. (Yield 37.2mg) ^1^H NMR (500 MHz, D_2_O) δ 5.33 – 5.25 (m, 2H), 5.24 – 5.18 (m, 2H), 4.90 – 4.78 (m, 5H), 4.10 (d, *J* = 7.8 Hz, 5H), 4.05 (s, 1H), 3.42 – 3.32 (m, 2H), 3.04 – 2.92 (m, 2H), 2.90 (s, 1H), 2.64 (s, 1H), 2.14 (d, *J* = 9.3 Hz, 1H), 2.09 (t, *J* = 7.4 Hz, 3H), 2.01 (s, 2H), 1.51 – 1.34 (m, 29H), 1.17 (s, 3H). [M+H] 262.

### Cell Culture Media Preparation

HEK293 Cells: Dulbecco’s Modified Eagle Medium (DMEM) [Gibco 11995-065]. Caco-2 Cells: DMEM high glucose w/L-glutamine without pyruvate [Gibco 11965-092] was mixed with 10%; Fetal Bovine Serum (FBS) One-Shot [A5670401], 1% 100X Minimal Essential Medium (MEM) nonessential amino acids [Gibco 11140-050], and 1% 100X Penicillin-Streptomycin (PEST) [Gibco 15140-122].

### Bacterial Culture Media Preparation

M9 minimal salts media was prepared mixing 1X M9 salts (Sigma), 22.2mM D(+)-Glucose, 2mM MgSO_4_, and 100µM CaCl_2_ in autoclaved H_2_O.

### Cell Viability Assays

HEK293 cells cultures were detached from T25 flasks (Fisher) and diluted to 2.5 x 10^4^ cells/mL (<5% dead confirmed via trypan blue). Cells were grown for 24hrs at 37°C in 5% CO_2_ regulated incubators. After 24hrs, hydroxamates were added in 2-fold dilutions from 200µM to 1.56µM. Controls of media only and vehicle addition were also generated. Plates were then incubated under the same conditions for an additional 48hrs. Following compound-cell incubation, CellTiter-Glo reagent (Promega) was added following manufacture procedure.^47^ Luminescence was recorded on 96-well plate reader and data was analyzed in GraphPad Prism (version 11.2.0) for CC_50_ calculations.

### Microtiter Broth Dilution Assay

Minimal inhibitory concentration (MIC) analysis was performed utilizing a 2-fold serial dilution method of M9 minimal salts media prepared in house. Bacterial strains were obtained from ATCC or CDC.

### Time-Kill Kinetics Assay

Protocol was adapted from CLSI standards.^48^ *E. coli* BW25113 was diluted to 1x10^6^ cells/mL in M9 minimal media. 10mL of the inoculum was aliquoted to three conical tubes and 1X and 10X MIC for each drug, alahopcin, phenylalanyl-alahopcin, and trimethoprim, was added. Drug concentrations were determined though media removal and addition of corresponding amount of 30mg/mL stock. A control growth was performed where no drug was added to media to demonstrate normal growth. Each conical tube was then incubated shaking (180rpm) at 37°C for 24hrs. At time intervals of 0, 1, 4, 6, 12, and 24hrs, 0.1mL samples of each was collected and serially diluted with PBS in microcentrifuge tubes. 10µL was then removed from each serial dilutions, spotted onto LB agar in triplicate and incubated at 37°C for 20-24hrs. Kill curve was plotted by taking average of each CFU/mL for compounds at each time point.

## CONCLUSIONS

As the economic incentives for the development of new antimicrobial agents continue to diminish, it will become important to identify streamlined processes to identify quality developmental candidates. One important source for identifying new agents are the legacy collections of antimicrobial compounds isolated and characterized during the “golden age” on anti-infective drug discovery. We have prioritized identifying previously discovered natural products with structural features reflective of those associated with the ability to enter important Gram-negative pathogens. In this work, we profiled two known hydroxamate natural products and two semi-synthetic derivatives to determine if this class of antibacterials would show broad and potent activity against current isolates of highly drug-resistant pathogens. The parent natural product alahopcin displays very high levels of activity against a panel of *E. coli* and *K. spp*. isolates harboring many of the most common drug resistance elements. Appreciable anti-pseudomonal activity was also observed. The effect of media appears strong, and the compounds show greater activity in nutrient-limited environments. From a developmental perspective, the low molecular weight and high water solubility of alahopcin and related compounds suggest that they could be particularly useful as parenteral agents for treating Gram-negative bacteremia or application in the treatment of urinary tract infections. Current efforts are focused on determining the mechanism of action of these hydroxamates and further investigation into the effects on different infection environments on the activity of the agents.

## AUTHOR INFORMATION

### Corresponding Author

*Dennis L. Wright. Department of Pharmaceutical Sciences, University of Connecticut, 69 North Eagleville Road, Storrs, Connecticut, 06269, United States.

### Author Contributions

Z.L. conducted experimental work, including chemical synthesis, bacterial testing, mammalian cell assays, and data analysis. X.C. contributed to chemical synthesis, including troubleshooting and synthetic approaches. L.W. and D.W. contributed to conceptualization and development of the research direction. Z.L. prepared the initial manuscript, and Z.L., L.W., and D.W. contributed to writing, review, and editing. All authors approved the final version of the manuscript.

### Notes

The authors declared no competing financial interests.

## Acknowledgments

This work was funded through support of the National Institute of Health (NIH) grant funding (R21AI140734) and School of Pharmacy and Pharmaceutical Sciences. The authors would like to thank the UConn Proteomics and Metabolomics Facility (PMF) and NMR Facility for providing access to instrumentation used in this project. The authors also thank the M. K. Hadden Laboratory for providing access to laboratory space for cell culture experiments.

## Notes

### Competing Interest Statement

The authors have declared no competing interest.

